# EEG microstates change more rapidly and approximate entropy increases under the acute effect of psilocybin

**DOI:** 10.64898/2026.12.11.773293

**Authors:** Filip Novický, Devon Stoliker, Adeel Razi, Fleur Zeldenrust

**Author notes:** **Corresponding author:** Filip Novický.

## Abstract

Although the therapeutic potential of psilocybin has been documented, its effects on brain spatiotemporal dynamics remain incompletely understood. Using EEG microstate and approximate entropy analyses, we compared repeated measurements from the same participants in two sessions: an open-label baseline session approximately one week before dosing, and a session after the administration of 19mg of psilocybin. In addition, a subset of the test subjects completed an 8-week Mindfulness-Based Cognitive Therapy program (N = 33). Recordings were obtained in four conditions: video watching, resting state, meditation and music listening, where during the last three conditions the subjects’ eyes were closed, whereas the subjects’ eyes were open in the first video condition. The results showed that psilocybin significantly altered spatiotemporal EEG patterns in these subjects, in particular during eyes-closed conditions, decreasing the average of all microstate durations while increasing transition rates as well as overall signal complexity of the original EEG signal as measured by approximate entropy. Microstate measures did not differ detectably between participants who had and had not completed MBCT. These findings reveal a context-dependent pattern: microstate effects were present in the eyes-closed conditions and largely absent during video watching, while the entropy increase extended across the whole scalp with eyes closed and remained over the occipital cortex during video watching. This combination of EEG microstate and entropy analyses supports the view that psilocybin increases the complexity of the electrophysiological signal with faster microstate changes.

## 1 Introduction

Psilocybin, a serotonin 5-HT2A receptor agonist and the main psychoactive compound in Psilocybe mushrooms, markedly alters large-scale neural activity (Nichols, 2016; Vollenweider and Preller, 2020; Stoliker et al., 2022) and has become widely used to study human brain dynamics. While its therapeutic potential in treating various psychiatric disorders has been well-documented (Carhart-Harris et al., 2021; Goldberg et al., 2020; Griffiths et al., 2018), the precise mechanisms by which psilocybin modulates the dynamics of neuronal activity remain not completely understood.

Emerging evidence from computational models (Herzog et al., 2023) and electrophysiological recordings (Savino and Nichols, 2022; Shinozuka et al., 2024) suggests that psychedelics alter the temporal organization of brain activity by increasing its complexity and diversity (Viol et al., 2019; McCulloch et al., 2023; Mediano et al., 2024; Singleton et al., 2021; Siegel et al., 2024). Yet direct examination of these spatiotemporal dynamics in humans using high-temporal-resolution methods remains limited (Muthukumaraswamy et al., 2013; Mediano et al., 2024). To account for this gap, we apply two complementary analytical approaches that offer new understanding of spatiotemporal brain organization: microstate analysis and approximate entropy. EEG microstate analysis characterizes brain activity as a sequence of quasi-stable spatial configurations of the scalp potential field (Pascual-Marqui et al., 1995). These microstates, typically lasting tens of milliseconds (Zanesco, 2024), have been associated with the coordinated activity of large-scale neural networks and have been linked to various cognitive processes such as attention, memory, and decision making (Michel and Koenig, 2018; Khanna et al., 2015). Measuring how long each microstate lasts and how often the brain switches between these therefore gives a millisecond-scale readout of the temporal stability of these spatial configurations and of the rate at which the brain dynamically transitions from one configuration to the next. To complement global microstate metrics, we computed approximate entropy (ApEn), which quantifies local, electrode-level signal irregularity and unpredictability (Pincus, 1991; Cannard and Delorme, 2022). Whereas microstates track whole-scalp state switching, ApEn captures finer moment-to-moment voltage fluctuations.

We apply both methodologies mentioned above to the PsiConnect dataset (Novelli et al., 2026), which consists of EEG recordings from subjects before and under a pharmacological treatment (psilocybin). The structure of the dataset allows for the examination of four distinct cognitive states (’conditions’): eyes open movie watching, and eyes-closed rest, meditation, and music listening. This can help us to understand how psilocybin’s effects vary with sensory input and attentional demands. Moreover, the dataset includes subjects who completed an 8-week Mindfulness-Based Cognitive Therapy (MBCT) training and subjects who did not (non-MBCT). Hence, we can also analyze whether brain dynamics, and their change under psilocybin, differ between participants who did and did not complete MBCT (Kuyken et al., 2016b; Teasdale et al., 2000). Comparing these four conditions lets us test whether psilocybin’s electrophysiological effects depend on external sensory drive and attentional state (Carhart-Harris et al., 2014; Schartner et al., 2017; Barrett et al., 2018).

Building upon previous observations of altered connectivity and dynamics under psychedelics (Carhart-Harris et al., 2014; Singleton et al., 2021; Siegel et al., 2024), this study addresses three key questions in the largest single-site acute psychedelic imaging sample to date:

1. How does psilocybin alter the spatiotemporal organization of EEG activity, as measured by microstate dynamics and signal complexity?
2. Do psilocybin’s effects differ across cognitive states with varying sensory input and attentional demands (eyes open, closed eyes, meditation, music)?
3. Do EEG dynamics or acute psilocybin-related changes differ between participants who completed MBCT and those who did not?

Because no EEG was acquired before MBCT training and allocation was not randomised, the third question is framed as an association with group membership rather than as an effect of MBCT. In general, addressing these questions characterizes how psilocybin changes millisecond-scale brain dynamics across resting, meditative, and sensory-driven states within the same participants, extending earlier work on context-dependent psychedelic neurodynamics (Mediano et al., 2024).

Based on previous reports of increased neural signal diversity under psychedelics, we expected psilocybin to shorten microstate duration, increase switching rates, and increase EEG signal entropy.

## 2 Results

This study investigates the acute effects of psilocybin on the temporal dynamics of EEG activity across different conditions. Following the questions stated in the introduction, we used two methods to answer these: microstate analysis to examine the spatial structures of the EEG signal across time, and approximate entropy to capture moment-to-moment fluctuations. We first identified the microstate topographies. We then compared participants who received MBCT training (MBCT group) with those who did not (non-MBCT group). We compared the differences between these groups in microstate duration and transitions across all 30 microstate metrics in the four conditions. Finally, we analyzed psilocybin’s effects on EEG dynamics through both microstate and entropy analyses.

The design is within-participant, so all psilocybin-versus-baseline comparisons are paired; their effective sample size is the number of participants with usable recordings in both sessions, which was 34 for video, 48 for resting state, 51 for meditation and 49 for music (Table 2); for the microstate metrics, the shared-variance exclusion (Section 4.4.1) lowered it to 17–44 pairs per test, and to 6–15 for the values across all microstates.

### 2.1 Decomposing the EEG signal into microstates

First, we aimed to assess whether the EEG signal could be summarized by a small set of recurring whole-scalp voltage topographies and how these configurations succeed one another over time, which lets us track the moment-to-moment organization of large-scale spatially coordinated activity, by using EEG microstate analysis. Therefore, we needed to first identify microstate topographies. Four microstate topographies were identified using Atomize and Agglomerate Hierarchical Clustering (AAHC) (see section 4.4.1 and (Murray et al., 2008; Von Wegner et al., 2018)): right-frontal left-posterior (microstate A), left-frontal right-posterior (microstate B), midline fronto-occipital (microstate C), and a maximum at the parieto-occipital region (microstate D). These are shown in Figure 3.

To assess the performance of the AAHC clustering method, we examined the total explained variance, which represents how well the four clusters reconstruct the raw dataset. This analysis included all microstates, including those that did not meet the criterion of sharing at least 60% of variance with the reference clusters (Figure 4, see Methods section 4.4.1 for details). The total explained variance using the four clusters was 65.84% in the psilocybin session and 66.61% in the baseline session. For the four cognitive states (where psilocybin and baseline sessions were grouped together), it was 59.89% for video, 68.52% for resting, 67.27% for music, and 68.19% for meditation. For the MBCT and non-MBCT groups, it was 65.98% for MBCT and 66.56% for non-MBCT. Explained variance was lower in the video condition than in each eyes-closed condition, in both sessions (Wilcoxon signed-rank test, all FDR < 0.001; Supplementary Table S6). It was also lower in the psilocybin session than at baseline during resting state and meditation (by 2.9 and 2.6 percentage points; FDR = 0.002 and 0.005), but not during video or music (in music, all four microstate durations nevertheless shortened; Section 2.4), and it did not differ between the MBCT and non-MBCT groups.

### 2.2 No detectable difference associated with MBCT group

Having validated our microstate decomposition approach, we began with the group comparison, since whether the MBCT and non-MBCT participants could be pooled determined how the remaining analyses were conducted. We examined whether microstate dynamics differed between the two groups by comparing all 30 microstate metrics (i.e., the occurrence, duration, coverage and mean GFP of each of the four microstates, the 12 directed transition probabilities, and the total occurrence and mean duration across microstates) between the MBCT and non-MBCT groups, separately for each condition and each session (the full list of the 30 metrics is given in Supplementary Table S2; see also Section 4.5). This means there were 4×30=120 tests for the baseline session, and the same amount for the psilocybin session. Every metric was compared with the same two-sided Mann–Whitney U test (Section 4.5). After the FDR (False Discovery Rate) correction for both psilocybin and baseline, the results indicated that there were no significant differences between MBCT and non-MBCT for any of the conditions or measured variables (Supplementary Table S2 and S5). Hence, for the following analyses, the MBCT and non-MBCT were grouped together. This increased the number of participants per group, which naturally leads to a larger statistical power.

All comparisons in Sections 2.2–2.5 tested the same 30 microstate metrics (listed in Supplementary Table S2) across groups (Section 2.2), conditions (Section 2.3), and sessions (Section 2.4), with directed transitions and coverage reported separately in Section 2.5.

### 2.3 Effect of condition

After decomposing the EEG signals into microstates and comparing the MBCT and non-MBCT groups, we assessed the effect of the four conditions (video, resting state, meditation, music) by comparing the same 30 microstate metrics within each session separately. Whereas Section 2.2 asked whether these metrics differed between trained and untrained participants, here we asked whether what the participant was doing changed them. The overall trend of the microstate metrics changes are summarized in Table 1, and the complete set of results can be found in Supplementary Table S3. Because we performed a large number of pairwise comparisons, all reported p-values were corrected for multiple comparisons with the Benjamini–Hochberg False Discovery Rate (FDR) procedure (Benjamini and Hochberg, 1995). For these condition comparisons, the correction was applied jointly across all tests (30 microstate metrics *×* 6 pairwise comparisons among the four conditions *×* 2 sessions; see Supplementary Section ‘Statistical comparisons’).

**Table 1:** Difference between video and other conditions. Direction of the differences in mean GFP, mean duration and occurrence between the video condition and each of the other three conditions (resting state, meditation and music). Arrows indicate whether each metric was higher (*↑*) or lower (*↓*) in the video condition. All 36 comparisons were significant in the baseline session and 34 of 36 in the psilocybin session. *^†^*Exceptions in the psilocybin session (same direction, not significant): microstate A occurrence for video versus resting state, and microstate A duration for video versus music (Supplementary Table S3).

| Microstate A | Microstate B | Microstate C | Microstate D |
|---|---|---|---|
| Mean GFP ↓ | Mean GFP ↓ | Mean GFP ↓ | Mean GFP ↓ |
| Duration ↓<sup>†</sup> | Duration ↓ | Duration ↓ | Duration ↓ |
| Occurrence ↑<sup>†</sup> | Occurrence ↑ | Occurrence ↑ | Occurrence ↑ |

In both the baseline and psilocybin sessions, the video condition differed from all other conditions on most of these metrics (occurrence, duration and mean GFP in particular). Of the 57 significant differences between conditions in the baseline session, 46 were comparisons between video and the other conditions. Similarly, in the psilocybin session 34 of the 36 significant differences were comparisons between video and the other conditions. Across all microstates, the video condition showed a lower mean Global Field Power (GFP, see section 4.4.1), a shorter average duration, and a higher occurrence for all four microstates than the other conditions (Table 1). The video condition also showed more artifacts, fewer participants after cleaning (Table 2), and a lower explained variance than the other conditions.

**Table 2:** Final number of recordings for each subgroup (MBCT = trained meditators; non-MBCT = no training in meditation), in both psilocybin and baseline sessions, for all four conditions. The last two rows indicate how many participants had both EEG recordings for psilocybin and baseline available after cleaning.

| Session | Group | Video | Resting State | Meditation | Music |
|---|---|---|---|---|---|
| Baseline | Non-MBCT | 24 | 28 | 29 | 29 |
|  | MBCT | 29 | 31 | 31 | 31 |
| Psilocybin | Non-MBCT | 17 | 25 | 26 | 24 |
|  | MBCT | 22 | 27 | 28 | 28 |
| Shared subjects | Non-MBCT | 15 | 23 | 25 | 23 |
|  | MBCT | 19 | 25 | 26 | 26 |

In the eyes-closed conditions, the baseline session yielded 8 significant differences in mean GFP across microstates between resting state and the two attentional conditions (meditation and music). In the psilocybin session, only 1 such difference remained for microstate A in the music vs resting-state comparison (Supplementary Table S3). In conclusion, we found that the difference between conditions (in occurrence, duration and mean GFP) was most prominent between the video condition and the eyes-closed conditions, in both sessions.

### 2.4 Effects of psilocybin on microstate dynamics

We compared occurrence rate (Hz), mean duration (ms), and mean Global Field Power (GFP, µV) between the baseline and psilocybin sessions (Section 4.4).

First, we looked at the occurrence rate. Psilocybin significantly increased the occurrence rate of all four microstates in the resting state, meditation, and music conditions (Figure 1A). In the video condition, only microstate D showed a significant increase. Second, for microstate duration (Figure 1B), psilocybin significantly decreased the duration of all four microstates in the resting state, meditation, and music conditions. In the video condition, only microstate B showed a significant decrease in duration. These effects are complementary rather than contradictory, and they also explain why occurrence can rise for all four microstates at once. Occurrence is a rate (segments per second), not a proportion, so unlike coverage it is not constrained to be conserved across microstates: if every microstate segment becomes shorter, more segments of every type fit into each second, and all four occurrence rates can increase together. The quantity that is conserved is coverage (i.e., the fraction of total time each microstate occupies) which is approximately the product of occurrence and duration (coverage *≈* occurrence *×* mean duration). Because duration fell by roughly as much as occurrence rose, coverage was essentially unchanged (Section 2.5). This pattern is consistent with more rapid cycling through the same dominant microstate configurations, rather than a redistribution of the proportion of time occupied by each configuration.

**Figure 1:**
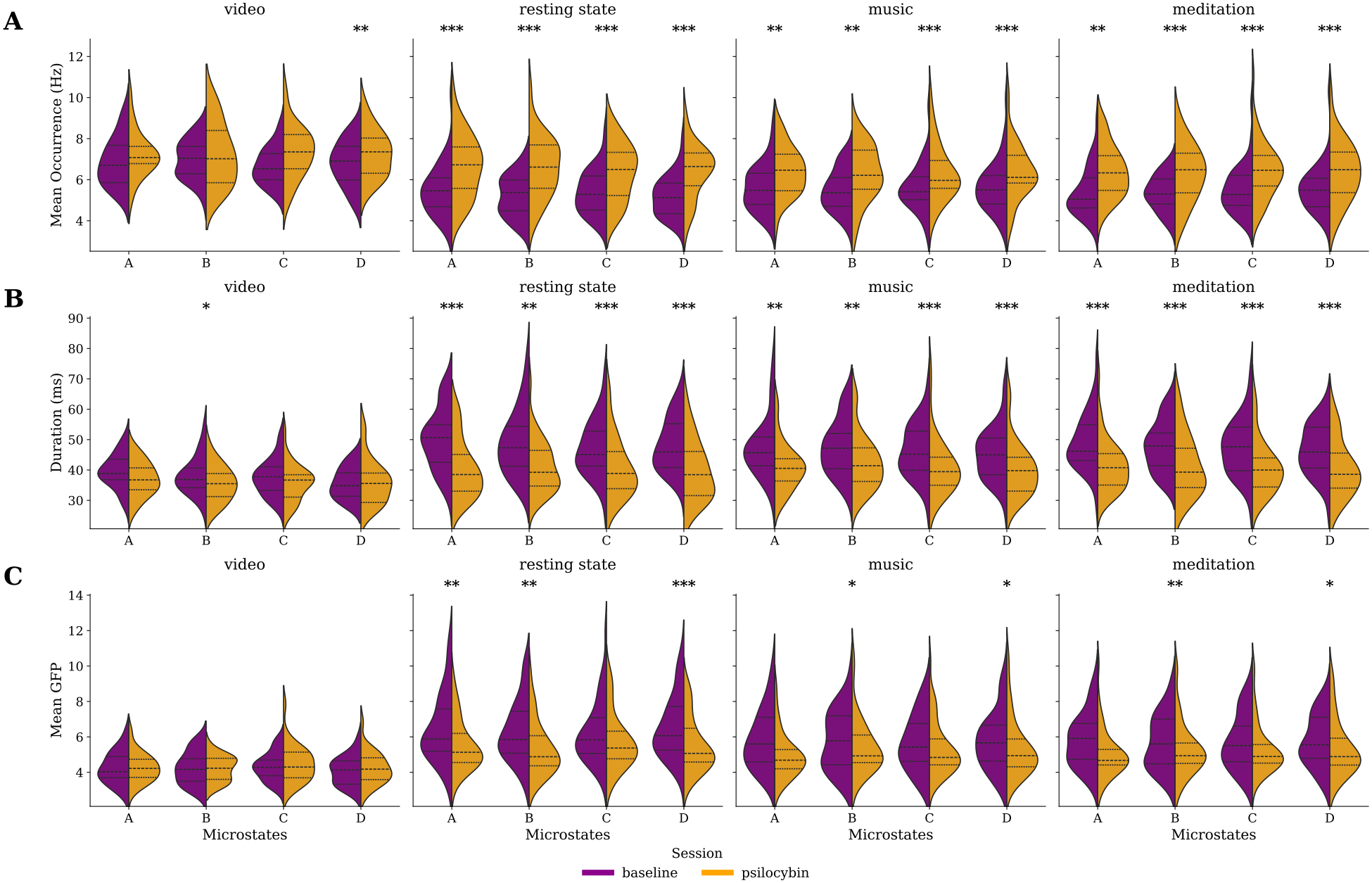
Effects of psilocybin on EEG microstate dynamics across different conditions. A) Microstate occurrence rate (number of times per second) for each microstate (A-D) during four conditions: video watching, eyes closed resting state, meditation, and music listening. B) Mean duration (in milliseconds) of each microstate in the four conditions. C) Global Field Power (GFP) for each microstate in the four conditions. Significant differences between psilocybin and baseline sessions (Wilcoxon signed-rank test, FDR-corrected across all 120 psilocybin-versus-baseline tests) are indicated by asterisks: *^∗^p*_FDR_ *<* 0.05; *^∗∗^p*_FDR_ *<* 0.01; *^∗∗∗^p*_FDR_ *<* 0.001. Note the differential effects of psilocybin across microstate classes and experimental conditions.

Third, the Global Field Power showed a significant reduction in the psilocybin session in microstates A, B, and D during the resting state, and in microstates B and D during meditation and music (Figure 1C). The video condition showed no significant GFP differences between psilocybin and baseline. Across all conditions, the GFP was lower during video watching than during eyes-closed conditions (Figure 1C).

Repeating these comparisons with the paired t-test instead of the Wilcoxon signed-rank test gave the same number of significant results (41 of 120) and the same conclusion for 116 of the 120 tests; the four that differed were all mean GFP comparisons close to the threshold (Section 4.5).

Overall, during eyes-closed conditions, psilocybin increased entry rates, shortened persistence, and reduced scalp field strength across microstates, whereas few changes appeared during video watching.

### 2.5 Directed transitions and coverage: condition and psilocybin comparisons

As a final step in the microstate analysis, we report two metrics that are part of the same 30 measures and were therefore tested in all comparisons above (Sections 2.2–2.4), but whose results we collected here so they can be discussed together: directed transitions and coverage. Directed transitions capture the order in which configurations follow one another (the rate at which one microstate is immediately followed by a particular other, e.g. the A *→* B transition), which the occurrence and coverage measures cannot reveal. Coverage measures the fraction of recording time occupied by each microstate, indexing changes in relative state dominance.

Across both comparison types, five directed transitions changed significantly. In the psilocybin-vs-baseline comparison (within each condition; Supplementary Table S4), two changed, both in the resting state: transitions from microstate B to D increased and from C to A decreased under psilocybin. In the condition comparison (among conditions, within each session; Supplementary Table S3), three changed, all in the baseline session and all in the video-vs-meditation contrast: A *→* B and B *→* A increased, and D *→* C decreased, in video relative to meditation. Recent work has shown that directed microstate transitions have low test–retest reliability (Kleinert et al., 2024), so these results should be interpreted with caution.

Coverage was almost completely stable. Of all coverage comparisons only one was significant: in the baseline session, microstate D showed lower coverage in video than in meditation (Supplementary Table S3). No coverage comparison between psilocybin and baseline reached significance.

In sum, psilocybin left both the repertoire of microstates (coverage) and their sequential ordering (directed transitions) largely intact, indicating that its main effect is on the speed of switching rather than on which configurations occur or the order in which they follow one another.

### 2.6 Approximate entropy

Microstate analysis describes the spatial configurations of the signal and how fast they succeed one another, but it does not measure how temporally complex or predictable the EEG time series at each electrode is. Therefore, we also performed an approximate entropy (ApEn) analysis which measures temporal predictability by assessing how reliably short sub-sequences of the signal predict their own continuations: regular signals yield low values and irregular ones high values (see Section 4.4.2 for detailed explanation).

Psilocybin increased ApEn at every one of the 64 electrodes in all three eyes-closed conditions (Figure 2, panels B, D and E; Supplementary Figure S1): resting state (all FDR < 0.001), meditation (all FDR < 0.001) and music (all FDR *≤* 0.003). The increase was largest during resting state (mean *δ*ApEn = 0.074), intermediate during meditation (0.061) and smallest during music (0.048). In the video condition the effect was spatially confined (Figure 2, panel C). Eleven electrodes reached significance; ten of them were over the posterior cortex (O1, Oz, O2, Iz, POz, PO4, PO8, P5, P6, P8) and one was left fronto-temporal (FT9) (*δ*ApEn 0.015–0.033, FDR 0.0002–0.047). With the paired t-test, eight of these electrodes remained significant, all posterior. The maximum of the effect lay over the occipital and parieto-occipital cortex in every condition (Supplementary Figure S1, panels B–E). Pooling conditions, the eight largest increases were at parietal, parieto-occipital and occipital electrodes.

**Figure 2:**
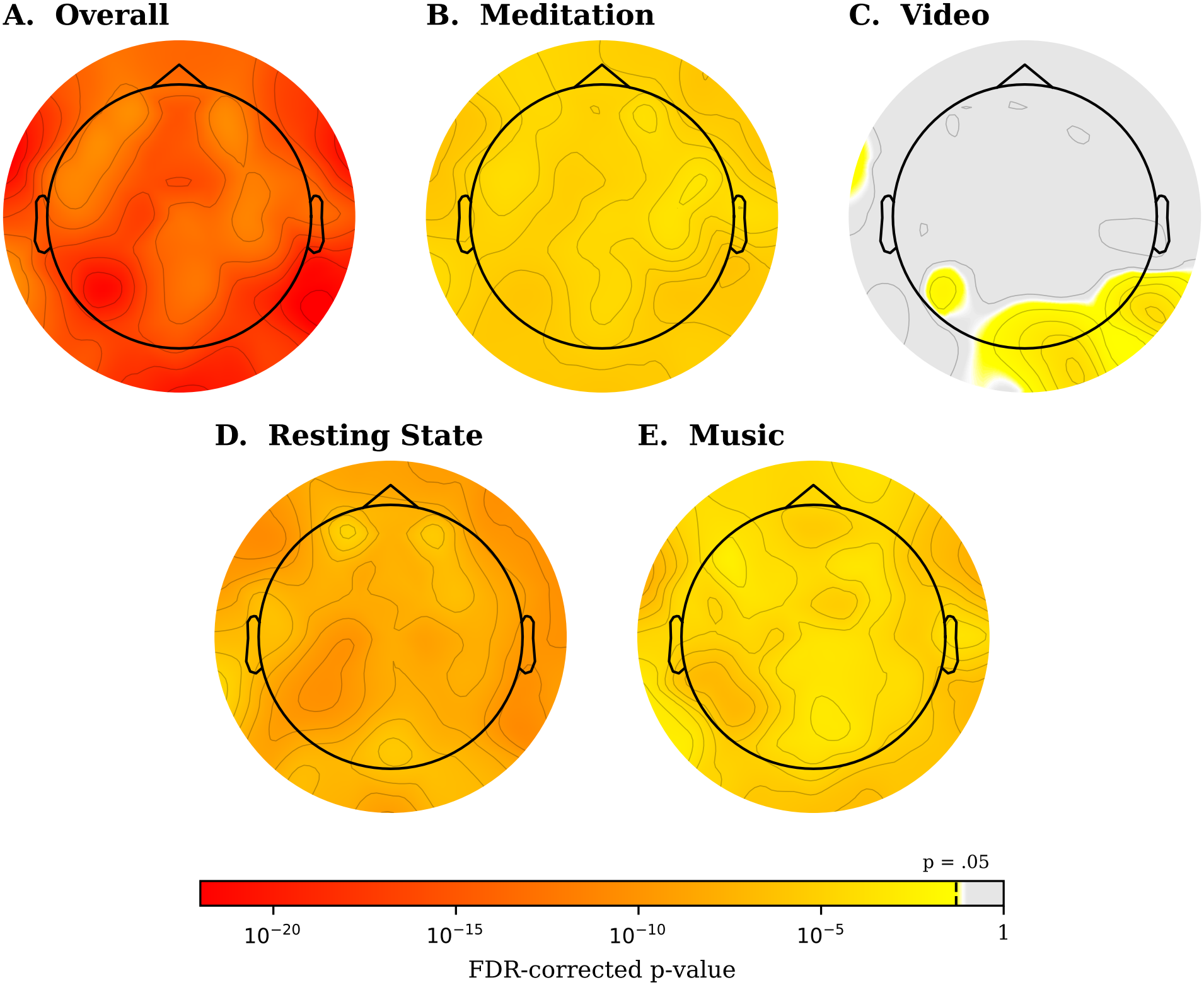
EEG Topomap Visualization: ApEn p-values across activities: Topographical maps showing the statistical significance of differences in Approximate Entropy (ApEn) between psilocybin and baseline sessions. Panels A-E represent the (A) Overall (i.e., all conditions), (B) Meditation, (C) Video, (D) Resting State, and (E) Music conditions. Electrodes rejected during preprocessing were reconstructed by spherical-spline interpolation, so every recording contributes all 64 electrodes (n = 182 pairs pooled from 51 participants and treated as independent; 48 resting state, 51 meditation, 49 music, 34 video). Significance maps show FDR-corrected p-values of the Wilcoxon signed-rank test at each electrode on a logarithmic scale, from grey (p *≥* 0.1) to red, with yellow at p = 0.05 and darker red showing a higher significance between the baseline and psilocybin sessions. The ApEn differences (psilocybin minus baseline) are shown in Supplementary Figure S1.

## 3 Discussion

We aimed to understand the effects of psilocybin on spatiotemporal brain dynamics. In order to do this, we analysed EEG recordings from the PsiConnect dataset (Novelli et al., 2026), in which EEG signals were recorded from the same participants in a baseline and a psilocybin session, across four conditions (video watching, rest, meditation and music listening); a subset of participants had previously completed Mindfulness-Based Cognitive Therapy (MBCT). We analysed the recorded EEG signals using two analysis methods: EEG microstate analysis and approximate entropy. The two methods provide complementary views: microstate analysis captures the temporal organization of spatial configurations, while ApEn quantifies moment-to-moment signal irregularity at individual electrodes. We found that the psilocybin session resulted, in the eyes-closed conditions, in all four microstates occurring more frequently and having shorter durations. Moreover, approximate entropy was elevated at every electrode in the three eyes-closed conditions, and over the occipital cortex in all four. The posterior maximum, present even during video watching, suggests that occipital signals may be particularly sensitive to psilocybin, consistent with previous evidence implicating visual cortical dynamics (Stoliker et al., 2025). So the results from both analysis methods pointed in the same direction: they indicate that psilocybin shifts the brain into a more rapidly switching, less temporally regular state.

Increased complexity of the neuronal recordings under the influence of psychedelic treatment has been reported across multiple recording methods, modalities and analyses. Using MEG, Schartner et al. (2017) reported increased Lempel–Ziv signal diversity under psilocybin, LSD, and ketamine, and Mediano et al. (2024) reported increased signal diversity under LSD relative to intravenous saline; changes in dynamic organization have been reported in fMRI signals of subjects under the influence of LSD (Singleton et al., 2021) and psilocybin (Siegel et al., 2024). In this same cohort, Stoliker et al. (2026) similarly observed that Lempel–Ziv complexity was highest in eyes-closed conditions and lower during the movie, directly mirroring the condition-dependent profile seen in our ApEn results. Our results add a microstate-level view of temporal organisation. Under psilocybin, the signal at each electrode became less regular from moment to moment (ApEn), and the whole-scalp configurations succeeded one another more quickly (microstates). The two measures changed together. Because both metrics derive from the same preprocessed data and depend on spectral power and autocorrelation (Dhanawansa et al., 2026), their convergence reflects internal consistency; confirming generalizability will require an independent dataset. The pattern is consistent with the entropic brain hypothesis (Carhart-Harris et al., 2014), which predicts increased dynamical diversity as an effect of psychedelics, although we do not directly test that framework in this report.

Our microstate results agree with those of Jajcay et al. (2026), who reported, in a placebo-controlled crossover study of 15 volunteers, shorter microstate lifespan, higher occurrence and more GFP peaks under psilocybin, with largely preserved coverage. Although our baseline session was open-label and always preceded the psilocybin session, this agreement with a placebo-controlled crossover design makes it less likely that expectancy or session order explains the duration and occurrence changes we observe. Their effects were strongest 50–100 min post-dose and partly persisted at 180–190 min; our recordings began approximately 150 min post-dose, so our results may underestimate the peak effect. The reduction in mean GFP we observe concerns field amplitude rather than peak density, so it does not contradict their increase in GFP peaks, and is consistent with the decreases in theta, alpha and beta power, alongside modest gamma increases during eyes-closed conditions, reported in this cohort (Stoliker et al., 2026; Dhanawansa et al., 2026).

The aforementioned effects were observed in the eyes-closed conditions (resting state, meditation, music). The video condition showed few significant differences between psilocybin and baseline sessions: among the microstate metrics only microstate D occurrence and microstate B duration changed, and the ApEn increase was confined to 11 mostly posterior electrodes. These weaker effects in the video condition likely reflect ocular artifacts, smaller paired sample size after cleaning, and lower explained variance rather than a true absence of eyes-open drug effects. The pattern is suggestive of a smaller effect with eyes open, but a properly powered eyes-open comparison would be needed to test this.

A noteworthy aspect of the microstate findings is that coverage (the proportion of time occupied by each microstate) did not change under psilocybin, while occurrence and duration did. Unchanged coverage alongside higher occurrence and shorter duration indicates faster switching among existing scalp topographies without altering the proportion of time spent in each state. However, EEG microstate analysis by nature forces the identification of EEG signal into 4 (or more) states (Mishra et al., 2020). If the scalp topography changes continuously rather than in discrete steps, the faster switching we observe may be read as a faster change of the topography, not as more frequent jumps between discrete configurations. The two measures used here are also complementary in a limiting way: microstates summarise the spatial configuration of the scalp field at single time points, whereas ApEn quantifies temporal irregularity at single electrodes. Neither captures how activity spreads across the scalp over time, so whether psilocybin also changes, for example, the speed or direction of propagating activity cannot be tested with them. Methods that extract recurring spatiotemporal patterns directly could address this, such as convolutive non-negative matrix factorization (Mackevicius et al., 2019; MacDowell and Buschman, 2020) or clustering of threshold-defined neural avalanches (Novicky et al., 2026). Applied to the same cohort, the latter identified recurring patterns that included both microstate-like topographies and travelling waves, and found that psilocybin shifted recurring sequences of these patterns from oscillating towards stable ones (Novicky et al., 2026).

The condition comparisons also showed that the GFP differences between passive rest on the one hand and meditation and music on the other in the baseline session (8 significant differences) were largely absent in the psilocybin session (1 significant difference). This is a small effect on a small set of comparisons and we treat it only as a tentative indication that psilocybin may reduce neurophysiological distinctions between passive and directed attentional states. It is in the same direction as a result from the same cohort, in which the separation in global functional connectivity between eyes-closed conditions and eyes-open movie watching was reduced under psilocybin (Stoliker et al., 2026). Testing this properly would require a study designed for that contrast.

We found no detectable difference in microstate dynamics between the MBCT and non-MBCT groups, in either session. Meditation training can alter microstates: Zanesco et al. (2021) reported shorter durations and weaker fields across all four classes after two three-month residential retreats, a practice volume more than an order of magnitude greater than the 8-week programme here. The same null has been reached in this cohort with different methods, with no difference in functional connectivity modularity between the two groups (Stoliker et al., 2026). This null result is also consistent with prior reports that 8 weeks of mindfulness training does not produce robust changes in sustained attention (MacCoon et al., 2014), though others have reported effects (Kuyken et al., 2016a; Zimmerman et al., 2019). The present analysis cannot rule out smaller group differences on metrics we did not examine.

### 3.1 Limitations

Several limitations apply to the results. First, the experimental conditions were presented in a fixed order (video, resting state, meditation, music), which prevents us from separating condition effects from order effects. The four recordings spanned about 22 minutes, so systematic decay of drug effects across conditions is unlikely to fully explain the differences at the group level (Carhart-Harris et al., 2011), but the fixed order remains a confound. Future studies should counterbalance condition order.

Second, the video condition was disproportionately affected by ocular artifacts, which led to more aggressive cleaning, fewer usable datasets, and a lower total explained variance from the four-microstate decomposition. More video recordings were lost under psilocybin than at baseline (17 and 22 against 24 and 29); if the excluded participants were not the same individuals in both sessions, the surviving paired sample may be selected rather than merely smaller. The reduced sensitivity in this condition is a likely contributor to the scarcity of significant psilocybin effects there, and conclusions about eyes-open states should accordingly be drawn cautiously.

Third, the microstate analysis used four clusters, following the standard convention in the literature (Koenig et al., 1999; Michel and Koenig, 2018). The optimal number of clusters remains debated, and a different choice could change some quantitative outcomes (Nagabhushan Kalburgi et al., 2023).

Fourth, the 30 microstate metrics are strongly correlated with one another (e.g., occurrence, duration and coverage of the same microstate), so the tests are not independent. The Benjamini–Hochberg FDR correction remains valid under this kind of positive dependence (Benjamini and Yekutieli, 2001), but applied across many tests it can favor false negatives (Benjamini and Hochberg, 1995), and individual near-threshold results should be read with that in mind.

### 3.2 Conclusion

Using complementary microstate and approximate entropy analyses, we showed that psilocybin shifts EEG dynamics toward more frequent microstate transitions, shorter microstate durations, and higher signal complexity. These effects were observed in the eyes-closed conditions; the video condition was confounded by artifacts and reduced data quality, and we therefore refrain from drawing conclusions about eyes-open states from it. Microstate coverage was unchanged, indicating that psilocybin alters switching of spatially coordinated activity rather than the repertoire of states expressed. These dynamics did not differ detectably between participants who had and had not completed MBCT. The combination of microstate and ApEn analyses offers a useful approach for characterizing spatiotemporal effects of psychedelics.

## 4 Materials and methods

This section explains the processing of PsiConnect data from (Novelli et al., 2026), the analyses used in this study and their statistical comparisons. The links to code repository and the PsiConnect dataset are available in the Data and Code Availability section.

### 4.1 Participants and procedure

EEG datasets from the PsiConnect project (Novelli et al., 2026) were used for this study. The PsiConnect dataset consists of recordings from 65 recruited participants (63 after preprocessing) that were assigned to two groups: MBCT (N=33, average age = 35.52; SD = 10.64; range = 20 — 54; 14 women, 1 non-binary) and non-MBCT (N = 30, average age = 40.03; SD = 10.85; range 19 — 53; 16 women). The actual numbers per condition are lower based on paired comparisons used (34 participants for video, 48 for rest, 51 for meditation, and 49 for music). The assignment was non-randomized and balanced. The MBCT group followed a routine of meditating daily (around 20 minutes) and attended a meditation session lasting around 70 minutes every week. This lasted 8 weeks and followed the Mindfulness-Based Cognitive Therapy (MBCT) guideline (Williams and Penman, 2012). For more detailed information about the participants, please see Supplementary Table S1. The non-MBCT group did not engage in these activities.

EEG recordings were conducted at two time points: approximately a week before psilocybin intake (labeled as baseline) and directly after psilocybin intake (labeled as psilocybin). The intake consisted of 19mg of psilocybin administered by a trained doctor. The EEG recording happened roughly 150 minutes after the psilocybin intake. During both baseline and psilocybin EEG measurements, there were four consecutive recordings happening in the following order for each participant — watching a video, resting state (with the only condition that the eyes were kept closed), guided meditation, and listening to music. Note that in a few cases, the order was changed due to a malfunctioning of equipment. The first three recordings lasted for 5 minutes, while the last one – music – lasted for 7 minutes.

### 4.2 EEG Data Acquisition

A BrainAmp MR Plus EEG device with 64 channels was used in the Psiconnect project with the 10-10 system. The sampling rate was 500Hz, with the electrode *FCz* —located in the frontal midline—set as the acquisition reference. Participants were seated comfortably in an upright position during the measurements.

### 4.3 Preprocessing

The datasets were preprocessed using EEGLAB (Delorme and Makeig, 2004) following the following steps:

1. Re-referencing to average and bandpass filtering (1-40 Hz). Average referencing involves taking the mean voltage of all electrodes at each time point and subtracting it from each individual electrode’s voltage. Note that this process is particularly helpful when dealing with topographical maps, as this method keeps the distribution of individual electrodes relative to each other (Murray et al., 2008; Dien, 1998).
2. Automated artifact removal using the CleanRawData and Artifact Subspace Reconstruction functions in EEGLAB
3. Independent Component Analysis (ICA) for further artifact detection and removal using ICLabels (Pion-Tonachini et al., 2019)
4. Visual quality check using MICROSTATELAB’s k-means clustering (12 clusters) (Nagabhushan Kalburgi et al., 2023). Datasets with *>*7% unexplained variance underwent verification and manual cleaning of overlooked artifacts
5. Downsampling to a sampling rate of 125 Hz for Approximate Entropy analysis

Datasets with excessive electrode (more than 25%) or time segment removal (more than 66%) were discarded. Final dataset counts for each condition are presented in Table 2. Note that this cleaning procedure mostly affected the video condition, particularly in the psilocybin session.

### 4.4 Analysis Methods

#### 4.4.1 EEG microstate analysis

##### Global Field Power

EEG microstate analysis starts with computing the Global Field Power (GFP) from the pre-processed EEG recording as follows:

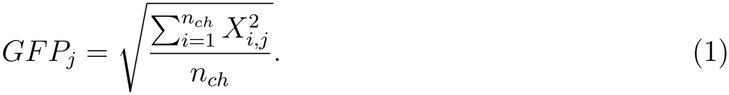

Here, *j* is the index of a given time point, *i* is the channel index, so 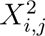 represents the squared value of a recorded channel value *i* at the time-step *j*. The final sum is then divided by the number of channels (*n_ch_*). Once the GFP is obtained, one also needs to obtain the peaks of these. The peaks are detected using the sign function:

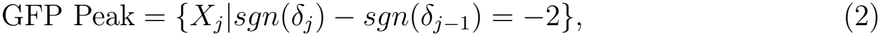

where *δ_j_* = *GFP_j_*_+1_ *− GFP_j_*. Thus, the value GFP Peak represents the peak time-points of the Global Field Power *GFP* in *X_j_*. In other words, *δ* is positive if the GFP signal increases and negative if it decreases. To get to -2, *δ_j_* needs to be negative and *δ_j−_*_1_ positive, so the signal goes from a rise to a decline, which is indeed the top of a peak. The GFP peak values are used in the clustering algorithm, because they represent time points where the electric field strength is maximal, providing patterns of brain activity with the highest signal-to-noise ratio (Murray et al., 2008). Additionally, using only GFP peaks rather than all time points reduces the computational load considerably (Jajcay and Hlinka, 2023).

##### Atomize and Agglomerate Hierarchical clustering

To identify the dominant spatial patterns at the GFP peaks obtained above, we employ the Atomize and Agglomerate Hierarchical Clustering (AAHC) method (Murray et al., 2008). Unlike the traditional modified k-means approach (Pascual-Marqui et al., 1995), AAHC provides a deterministic solution, thus yielding fully consistent results for every run (Murray et al., 2008; Von Wegner et al., 2018). This is because AAHC creates a topographic map for every GFP Peak value. Next, it starts removing the topographic map with the lowest global explained variance (Von Wegner et al., 2018), one per iteration. Once this is done, the components of the removed cluster are re-assigned to one of the remaining clusters. This is repeated until a final number of preselected clusters remain (Murray et al., 2008; Von Wegner et al., 2018), which in the case of this study is four, for consistency with previous research on microstates (Michel and Koenig, 2018). Once the clusters have been found, they are fitted back to the original data: only one microstate is assigned to every time step, determined by the highest explained variance out of all microstates. For more technical details on this process, please see (Von Wegner et al., 2018).

The final result of applying the procedure described above to our data is shown in Figure 3 (top row). These topographic maps are used as a reference for all the microstates in all individual datasets. The deterministic output of AAHC establishes rigour, as one can rely on always getting the same final topographic maps when running the same analysis on the same dataset, which is not necessarily the case with a stochastic modified k-means method. As such stochastic methods can be problematic for large datasets such as PsiConnect, we chose this deterministic method, although it is worth highlighting that it has been shown that both methods provide negligible differences when compared (Jajcay and Hlinka, 2023).

**Figure 3:**
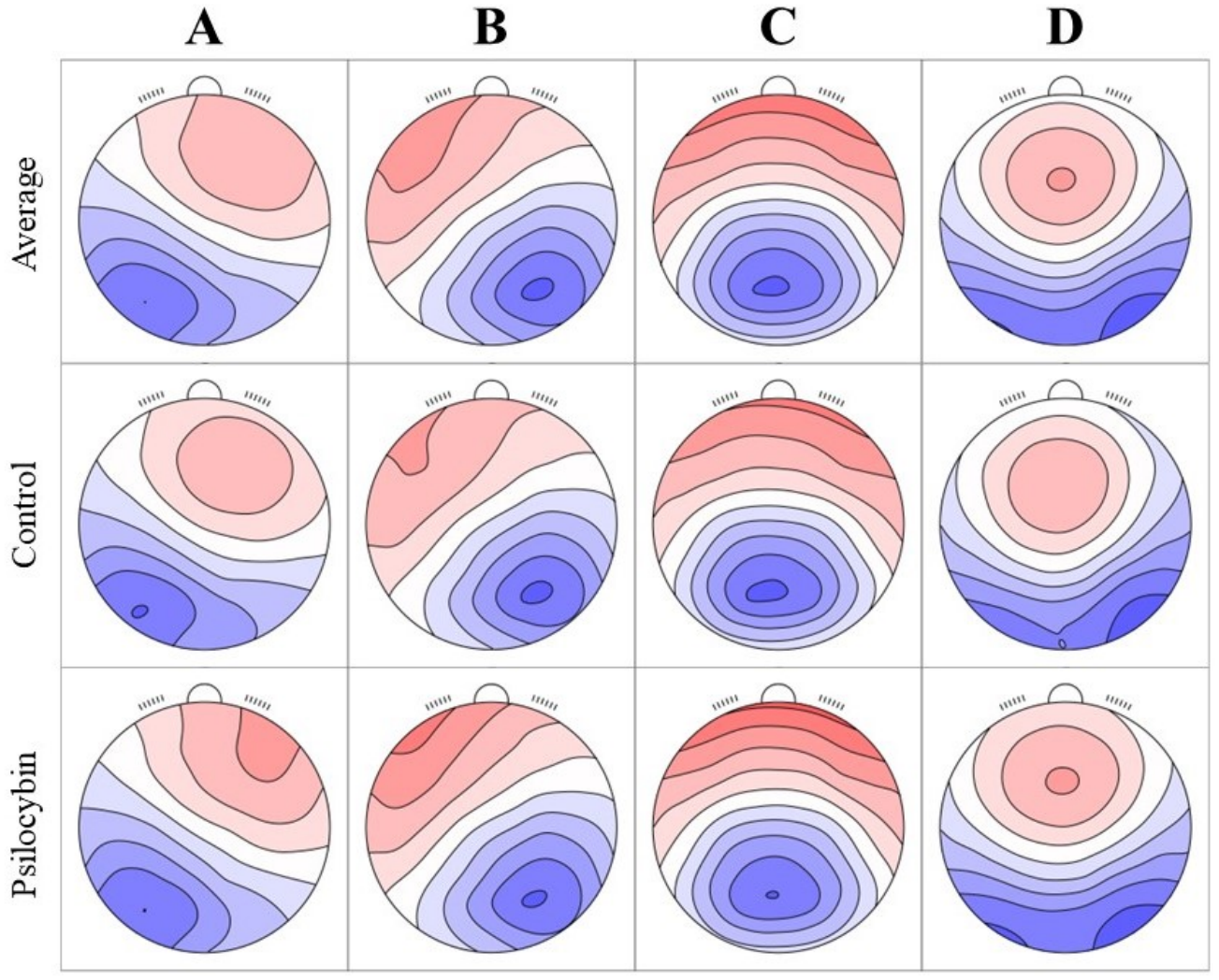
Topographies for the final four microstates: The first row shows the reference microstates, created by averaging across all datasets. These reference topographies were used as templates to ensure consistent labeling of microstates across individual datasets. The second and third rows display the average topographies for baseline and psilocybin sessions respectively, demonstrating their consistency with the reference templates. Red coloring indicates a positive voltage relative to the average reference, while blue indicates negative voltage. Note that these condition-specific averages are shown for visualization only and were not used for microstate labeling. The consistency between all three rows validates our microstate classification approach. Identical topographies with opposite polarities (reversed red/blue patterns) are considered the same microstate, as they represent the same neural configuration.

##### Shared Variance between individual and universal microstates

To ensure data quality, we quantified how well individual participants’ microstate topographies matched the reference topographies shown in Figure 3. This similarity was measured using shared variance, calculated as the squared spatial correlation coefficient between the voltage distributions of an individual’s microstate and its corresponding reference microstate (Nagabhushan Kalburgi et al., 2023). If an individual’s microstate topography shared less than 60% variance with its reference, that microstate’s statistics (its occurrence, duration, coverage, mean GFP and the transitions starting from it), as well as that recording’s values across all microstates, were excluded from subsequent analyses for that participant, because with such low shared variance, we cannot make any statement on the microstates, since they would not be representative. This quality control step resulted in excluding 17.4% of all microstates (299 of 1716) from further analysis. Importantly, this exclusion was applied only after the clustering procedure was completed and the microstates were used to explain the overall variance in the EEG signals. The distributions of shared variance values for each microstate type are shown in Figure 4. Microstates A and B required more frequent exclusion (21.21% and 22.38% of cases respectively) compared to Microstates C and D (13.52% and 12.59% respectively), suggesting that the latter two patterns were more consistently expressed across participants.

**Figure 4:**
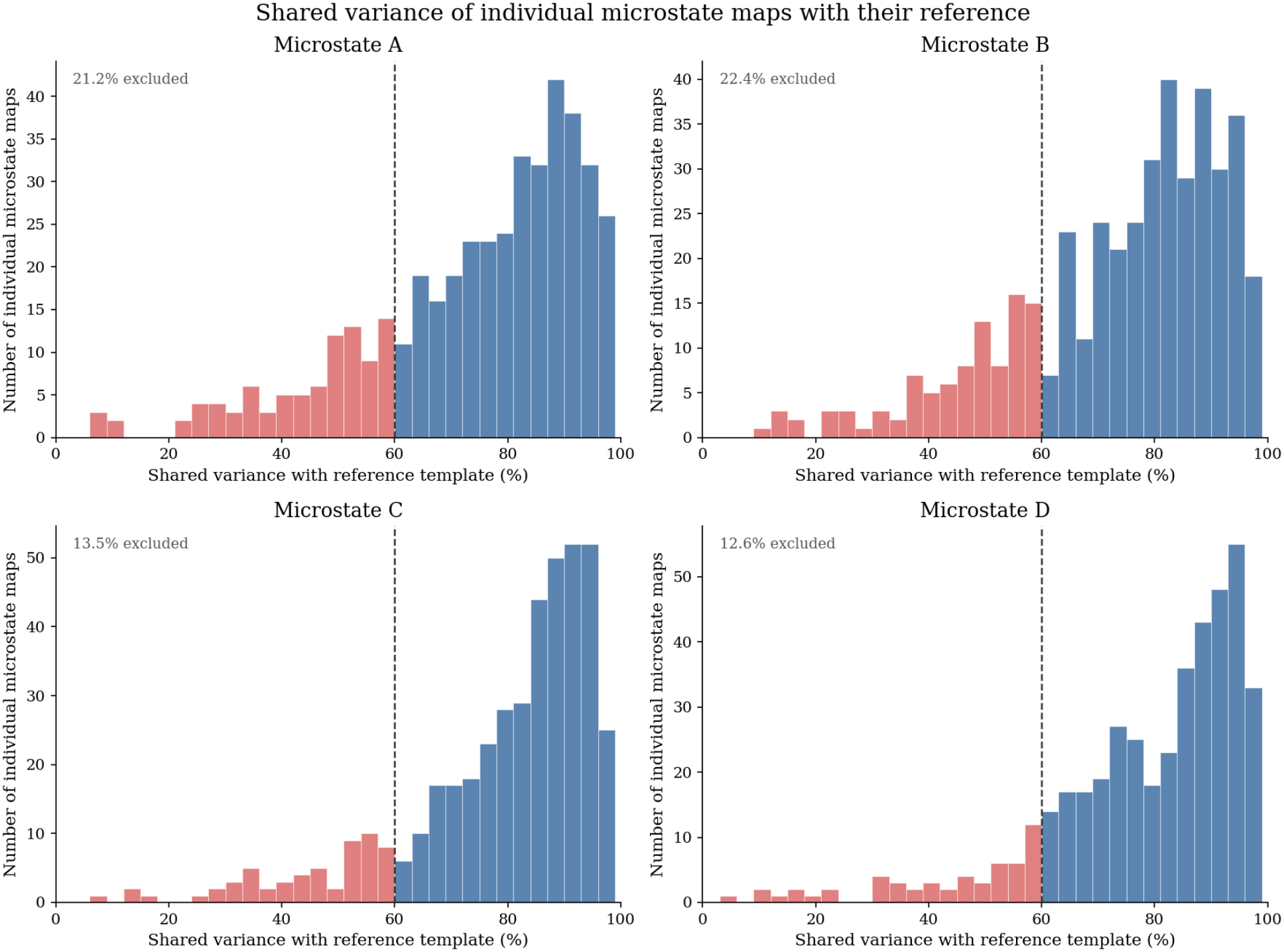
Distributions of shared variance between individual topographies with their reference: The dashed lines in all plots mark the threshold of 60% shared variance between individual dataset microstates and reference microstate. This is a threshold line and all information related to the individual cluster below 60% was removed from the analyses of microstate metrics.

#### 4.4.2 Approximate Entropy

Quantifying the complexity and regularity of the EEG signals was done with an Approximate Entropy (ApEn) algorithm (Pincus, 1991). ApEn is a statistical measure that quantifies the unpredictability of fluctuations in a time series. Lower ApEn values indicate more regular and predictable signals, while higher values suggest more complex and irregular signals. The ApEn algorithm processes the EEG data in non-overlapping sliding windows (5 s in our study ^1^) and computes the mean ApEn for each channel. ApEn computes whether there is a temporal structure in a vector (each electrode across time) by comparing the occurrences of *m* and *m* + 1-sized temporal signals within the vector. If there are more occurrences of *m* patterns than *m* + 1, the final value is higher, highlighting more random (or complex) structure in the signal, of shorter sequences. The code is available in the repository (see Data and Code Availability section), and the simplified pseudocode of the algorithm can be found in the Supplementary Materials at Section 5.2.

### 4.5 Statistical analyses

We used the MICROSTATELAB plugin in EEGLAB (Nagabhushan Kalburgi et al., 2023) in order to statistically measure the results of the microstate analysis of different groups, conditions and pharmacological treatments. 30 variables from the MICROSTATELAB plugin were analyzed (characterized in Supplementary Tables S2-S4) — apart from Total time of the dataset after removing artifacts and Total explained variance of the individual dataset by AAHC (the latter was tested separately; Supplementary Table S6). These 30 variables consisted among others of Occurrence (the frequency with which a microstate appears per second), Duration (the average time a microstate remains stable before transitioning to another microstate), Coverage (the percentage of total analysis time occupied by a specific microstate), and mean GFP (see Equation 1) for each of the four microstates. Next, for both occurrence and duration, a value across all microstates was also provided (i.e., the total occurrence of all four microstates and the mean duration of all microstate segments). The other variables consisted of transitions among all individual microstates. All comparisons can be found in the Supplementary materials in section ‘Statistical comparisons’.

#### 4.5.1 Statistical tests

The same test was used for every metric rather than chosen per comparison from the data. All within-participant comparisons (psilocybin versus baseline, and between conditions) used the two-sided Wilcoxon signed-rank test on the participants with data in both recordings being compared. The only between-participant comparisons (MBCT versus non-MBCT, and the psilocybin-minus-baseline change between these groups) used the two-sided Mann–Whitney U test. The same Wilcoxon signed-rank test was applied to approximate entropy at each electrode; the total explained variance of each recording was compared with the same tests as the microstate metrics (Supplementary Table S6). We chose rank-based tests because several metrics, in particular mean GFP and the directed transition probabilities, are skewed or bounded, and because they are less sensitive to individual outlying recordings. As a sensitivity analysis, all psilocybin-versus-baseline comparisons of microstate metrics and ApEn were repeated with the paired t-test (Section 2.4 and Supplementary Section 5.2). All tests were implemented in SciPy (Virtanen et al., 2020). P-values were corrected for multiple comparisons with the Benjamini–Hochberg False Discovery Rate (FDR) procedure (Benjamini and Hochberg, 1995); the families of tests over which each correction was applied are given in the Supplementary Materials section ‘Statistical comparisons’.

## Ethics Statement

The PsiConnect study protocol was approved by the Monash University Human Research Ethics Committee, and the trial was registered with the Australian New Zealand Clinical Trials Registry (ACTRN12621001375842). All participants gave written informed consent before baseline imaging and were informed that they could withdraw at any time without consequences. The present study is a secondary analysis of these data.

## Data and Code Availability

The code to produce the figures, obtain statistical analyses, and apply the ApEn algorithm is available on GitHub: https://github.com/filipnovicky/entropic_psilocybin. The PsiConnect dataset is openly available under a CC0 licence through OpenNeuro, and is described in (Novelli et al., 2026). Preprocessed recordings are available from the corresponding author on request.

## Author Contributions

F.N.: Conceptualization, Methodology, Formal Analysis, Writing - Original Draft, Visualization. D.S.: Data Curation, Writing - Review & Editing. A.R.: Conceptualization, Supervision, Writing - Review & Editing, Funding Acquisition. F.Z.: Conceptualization, Supervision, Writing - Review & Editing, Funding Acquisition.

## Declaration of Generative AI and AI-Assisted Technologies

During the preparation of this work, the authors used Claude (Anthropic) to assist in building the analytical framework, data analysis pipeline and language editing. After using this tool, the authors reviewed, validated, and edited the resulting code and outputs, and they take full responsibility for the content, accuracy, and scientific integrity of the final publication.

## 5 Supplementary materials

### 5.1 Demographics of participants

Table S1 provides a detailed description of participants from the PsiConnect dataset.

### 5.2 Details on Approximate Entropy

Below, we show pseudocode for analyzing the Approximate Entropy of the psychedelics influence:

#### Algorithm S1

Approximate Entropy Calculation

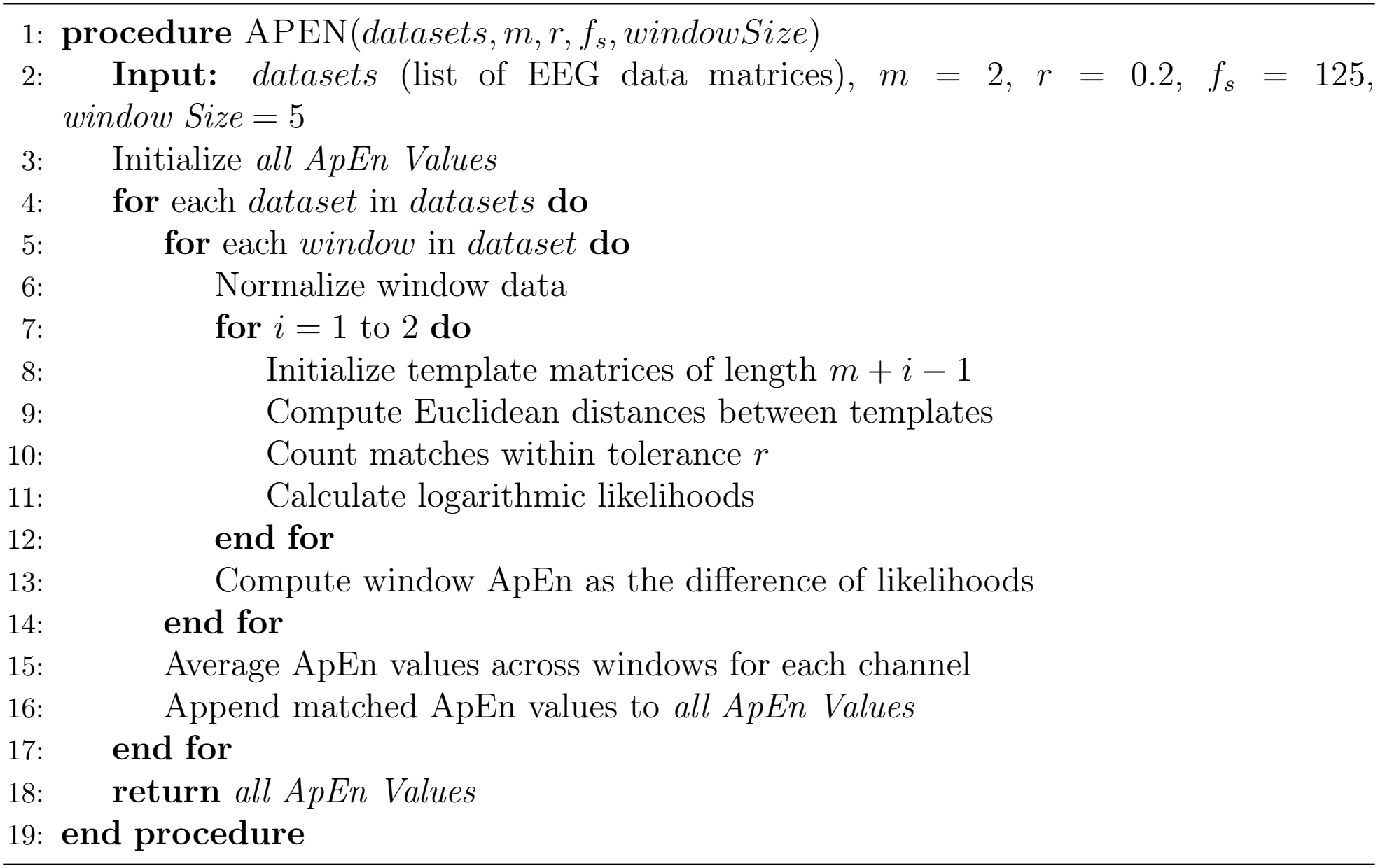

Here, *m* is the embedding dimension (set to 2), *r* is the tolerance (set to 0.2; because each window is z-scored per channel, r corresponds to 0.2 times that channel’s standard deviation within the window), *f_s_* is the sampling frequency in Hz (125 Hz in this study), and window Size is the size of the non-overlapping sliding window in seconds (default: 5s). Except for the sampling frequency, these parameters are selected by a researcher, and follow from previous literature (Pincus, 1991). A template vector is a subsequence of the time series data, representing *m* consecutive time points of one EEG channel within a given window. The same comparison is then repeated with template vectors of *m* + 1 time points. For visualization of what exactly ApEn is doing, the reader can visit this interactive website: https://github.com/filipnovicky/ApEn-Visualization.

By comparing sequences of length *m* with *m* + 1, we can quantify how predictable the signal is - if patterns matching at length *m* continue to match at length *m* + 1, this indicates greater regularity in the signal. The difference between these likelihoods provides a measure of the signal’s complexity, with larger differences suggesting more complex or chaotic signals and smaller differences indicating more regular patterns. To identify matching patterns, the algorithm employs the Euclidean distance between template vectors, calculated as the square root of the summed squared differences across the m time points of two templates. Lastly, the algorithm returns a vector containing the mean ApEn value for each EEG channel, averaged across all windows. The code and the final output are included in the repository.

**Table S1:** Detailed description of the participants.

| **Characteristic** | Med. (N=33) | Non-med. (N=30) |
|---|---|---|
| **Age**: Mean (SD) | 35.52 (10.64) | 40.03 (10.85) |
| Range | 20 - 54 | 19 - 53 |
| **Gender** |  |  |
| Female | 14 (42.42%) | 16 (53.33%) |
| Male | 18 (54.55%) | 14 (46.67%) |
| Non-binary | 1 (3.03%) | 0 (0.00%) |
| **Ethnicity** |  |  |
| Arab | 0 (0.00%) | 1 (3.33%) |
| Asian | 7 (21.21%) | 6 (20.00%) |
| Asian/White | 1 (3.03%) | 0 (0.00%) |
| Hispanic | 0 (0.00%) | 2 (6.67%) |
| White | 25 (75.76%) | 21 (70.00%) |
| **Handedness** |  |  |
| Ambidextrous | 0 (0.00%) | 1 (3.33%) |
| Left | 2 (6.06%) | 2 (6.67%) |
| Right | 31 (93.94%) | 27 (90.00%) |
| **Highest education** |  |  |
| Highschool | 0 (0.00%) | 1 (3.33%) |
| Postgrad | 10 (30.30%) | 14 (46.67%) |
| Postgrad (incomp.) | 6 (18.18%) | 2 (6.67%) |
| Tertiary dipl/cert | 0 (0.00%) | 2 (6.67%) |
| Tertiary (incomp.) | 1 (3.03%) | 0 (0.00%) |
| Trade/tech | 1 (3.03%) | 1 (3.33%) |
| Trade & tertiary | 0 (0.00%) | 1 (3.33%) |
| Undergrad | 10 (30.30%) | 5 (16.67%) |
| Undergrad (incomp.) | 5 (15.15%) | 4 (13.33%) |
| **Med. Exp. (3y)** |  |  |
| No | 23 (69.70%) | 17 (56.67%) |
| Yes | 10 (30.30%) | 13 (43.33%) |

Psilocybin and baseline ApEn were compared at each electrode with the Wilcoxon signed-rank test, the same paired test used for the microstate metrics, across participants with recordings of that condition in both sessions. P-values were corrected across the 64 electrodes with the Benjamini–Hochberg FDR procedure, separately for each condition and for the pooled overall contrast. Correcting across all 256 electrode-by-condition tests jointly left the three eyes-closed conditions unchanged (all 64 electrodes significant) and added four electrodes in the video condition (P3, PO3, PO7, TP10); we report the more conservative per-condition correction. Repeating the analysis with the paired t-test gave identical results in the pooled contrast and in all three eyes-closed conditions (all 64 electrodes significant), and 8 instead of 11 significant electrodes in the video condition (O2, P8, Oz, PO4, POz, P6, PO8, Iz). Figure S1 shows the ApEn differences at each electrode, whose p-values are shown in Figure 2.

**Figure S1:**
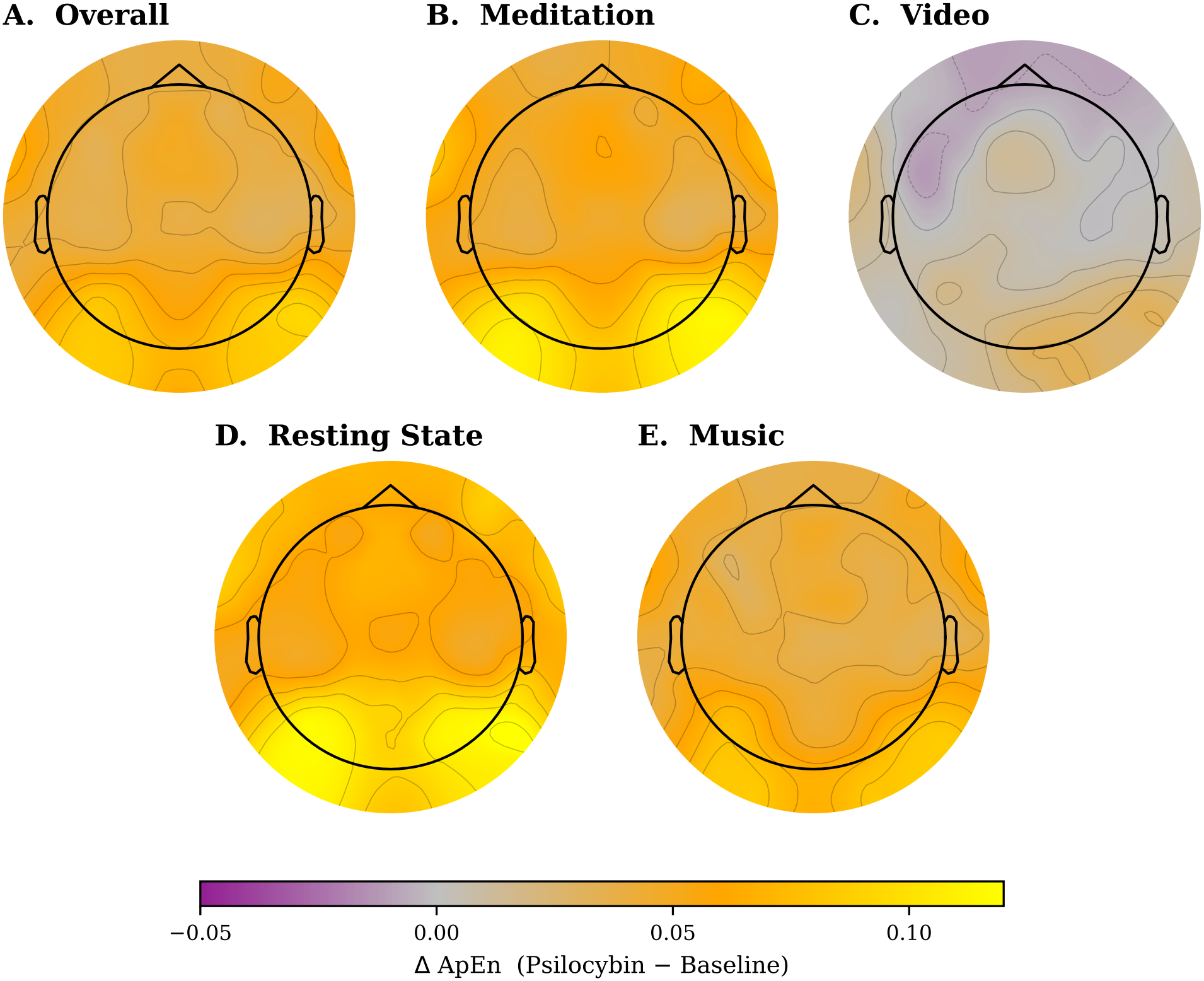
ApEn differences between psilocybin and baseline sessions: Topographical maps showing differences in Approximate Entropy (ApEn; calculated as psilocybin minus baseline) for (A) Overall (i.e., all conditions), (B) Meditation, (C) Video, (D) Resting State, and (E) Music; the corresponding p-values are shown in Figure 2. ApEn maps use a purple (-0.05) to yellow (+0.12) scale.

### 5.3 Statistical comparisons

Table S2 shows p-values for comparing participants who underwent the MBCT training with those who did not. The False Discovery Rate (FDR) correction was applied both within the baseline and psilocybin sessions independently, hence the FDR corrected 120 tests twice.

Table S3 compares conditions among each other, both within baseline and psilocybin sessions. In here, FDR was applied to all statistical comparisons, thus 360 tests underwent this procedure.

Table S4 shows FDR values for comparison of drug conditions. This analysis used the FDR correction for all 120 tests.

Table S5 compares the psilocybin-minus-baseline change between the MBCT and non-MBCT groups, using the same tests as Table S2. This analysis used the FDR correction for all 118 tests that could be run.

Lastly, Table S6 compares the total explained variance of the four-microstate decomposition (Section 2.1) between conditions, sessions and groups, using the same tests as for the microstate metrics. FDR correction was applied separately to the 12 condition, 4 session and 8 group comparisons.

**Table S2:** FDR corrected p-values of all the comparisons within four conditions of MBCT and non-MBCT groups: All comparisons used the two-sided Mann–Whitney U test. Metrics for Baseline and Psilocybin have been FDR corrected separately. Note that many values repeat (most baseline values are 0.9963). This is not because the datasets are identical but a property of the FDR correction: the Benjamini-Hochberg procedure sets each adjusted p-value to the smallest scaled p-value among tests with equal or larger raw p-values, so when no comparison approaches significance, most tests share the same adjusted value.

| Microstate | Metric | Baseline |  |  |  | Psilocybin |  |  |  |
|  |  | video | meditation | music | resting state | video | meditation | music | resting state |
|---|---|---|---|---|---|---|---|---|---|
| A | Mean Occurrence | 0.9963 | 0.9963 | 0.9963 | 1.0000 | 0.7940 | 0.7320 | 1.0000 | 0.7940 |
| A | Mean Duration | 0.9963 | 1.0000 | 0.9963 | 1.0000 | 0.7940 | 0.8294 | 1.0000 | 0.7940 |
| A | Mean GFP | 0.9963 | 0.9963 | 0.9963 | 0.9963 | 0.7940 | 0.7940 | 1.0000 | 0.8306 |
| A | Coverage | 0.9952 | 0.9963 | 1.0000 | 0.9963 | 1.0000 | 0.8306 | 1.0000 | 1.0000 |
| B | Mean Occurrence | 0.9963 | 0.9963 | 0.9963 | 0.9963 | 1.0000 | 1.0000 | 1.0000 | 1.0000 |
| B | Mean Duration | 0.9963 | 0.9963 | 0.9963 | 1.0000 | 0.7940 | 0.7850 | 0.7940 | 1.0000 |
| B | Mean GFP | 0.9963 | 0.9963 | 1.0000 | 0.9963 | 1.0000 | 0.7940 | 0.9021 | 0.9021 |
| B | Coverage | 0.9963 | 0.9963 | 0.9963 | 0.9963 | 0.7940 | 0.3049 | 0.7320 | 0.7940 |
| C | Mean Occurrence | 0.9963 | 0.9963 | 0.9963 | 0.9963 | 1.0000 | 0.7940 | 1.0000 | 0.7320 |
| C | Mean Duration | 0.9963 | 1.0000 | 0.9963 | 0.9963 | 1.0000 | 0.7940 | 1.0000 | 0.8306 |
| C | Mean GFP | 0.9963 | 0.9963 | 0.9963 | 0.9963 | 1.0000 | 0.7940 | 0.8846 | 0.7940 |
| C | Coverage | 0.9963 | 0.9963 | 0.9963 | 0.9963 | 1.0000 | 0.8946 | 1.0000 | 0.7320 |
| D | Mean Occurrence | 0.9963 | 0.9963 | 0.9963 | 0.9963 | 1.0000 | 0.7940 | 0.7940 | 0.8306 |
| D | Mean Duration | 0.9963 | 0.9963 | 1.0000 | 0.9963 | 1.0000 | 0.8946 | 1.0000 | 0.7940 |
| D | Mean GFP | 0.9963 | 0.9963 | 0.9963 | 0.9963 | 1.0000 | 0.7940 | 1.0000 | 0.8306 |
| D | Coverage | 0.9963 | 0.9963 | 0.9963 | 0.9963 | 1.0000 | 0.7940 | 0.7320 | 0.8306 |
| **Microstate Transitions** |  |  |  |  |  |  |  |  |  |
| - | A→B | 0.9963 | 0.9963 | 0.9963 | 1.0000 | 0.8846 | 0.8306 | 0.8306 | 0.7320 |
| - | A→C | 1.0000 | 0.9963 | 0.9963 | 0.9963 | 0.7320 | 0.7940 | 1.0000 | 0.7940 |
| - | A→D | 0.8772 | 0.9963 | 0.9963 | 0.9963 | 0.7940 | 0.7320 | 0.7320 | 0.8708 |
| - | B→A | 0.9963 | 0.9963 | 0.9963 | 0.9963 | 0.8306 | 0.7940 | 0.8306 | 0.7320 |
| - | B→C | 0.6253 | 0.9963 | 0.9963 | 0.9963 | 0.8306 | 0.3013 | 0.7320 | 0.7850 |
| - | B→D | 0.9963 | 0.9963 | 0.9963 | 0.9963 | 0.7940 | 0.7940 | 0.8306 | 0.7320 |
| - | C→A | 0.9963 | 0.9963 | 0.9963 | 0.9963 | 0.7320 | 0.8946 | 1.0000 | 0.7940 |
| - | C→B | 0.8772 | 0.9963 | 0.9963 | 0.9963 | 0.8306 | 0.3013 | 0.7940 | 0.9302 |
| - | C→D | 1.0000 | 0.9963 | 0.9963 | 1.0000 | 1.0000 | 0.7320 | 0.7940 | 0.7320 |
| - | D→A | 0.8772 | 0.9963 | 0.9963 | 0.9963 | 0.7940 | 0.7320 | 0.7320 | 0.7940 |
| - | D→B | 0.9963 | 0.9963 | 0.9963 | 0.9963 | 0.7940 | 0.8306 | 1.0000 | 0.7940 |
| - | D→C | 0.9963 | 0.9963 | 0.9963 | 0.9963 | 0.8306 | 0.7850 | 1.0000 | 0.7320 |
| **All Groups** |  |  |  |  |  |  |  |  |  |
| - | Mean Occurrence for All | 0.9963 | 0.9963 | 0.9963 | 0.9963 | 1.0000 | 1.0000 | 1.0000 | 1.0000 |
| - | Mean Duration for All | 0.9963 | 0.9963 | 0.9963 | 0.9963 | 1.0000 | 1.0000 | 1.0000 | 1.0000 |

**Table S3:** FDR corrected p-values of condition comparisons among each other both in baseline and psilocybin: This table provides all statistical comparisons, each calculated with the two-sided Wilcoxon signed-rank test over the participants with recordings in both conditions. Here, all the values (30 *·* 6 *·* 2 = 360) were FDR corrected. Arrows indicate whether the first condition was higher (*↑*) or lower (*↓*) than the second. V = Video; Me = Meditation; Mu = Music; RS = Resting State.

| Microstate | Metric | Baseline |  |  |  |  |  | Psilocybin |  |  |  |  |  |
|  |  | V vs Me | V vs Mu | V vs RS | RS vs Me | Mu vs RS | Mu vs Me | V vs Me | V vs Mu | V vs RS | RS vs Me | Mu vs RS | Mu vs Me |
|---|---|---|---|---|---|---|---|---|---|---|---|---|---|
| A | Mean Occurrence | <**0.0001**↑ | <**0.0001**↑ | <**0.0001**↑ | 0.9852 | 0.3007 | 0.3150 | **0.0017**↑ | **0.0020**↑ | 0.0539 | 0.1400 | 0.2466 | 0.5891 |
| A | Mean Duration | <**0.0001**↓ | <**0.0001**↓ | <**0.0001**↓ | 0.1241 | **0.0178**↓ | 0.7479 | **0.0159**↓ | 0.2538 | **0.0329**↓ | 0.4315 | 0.9077 | 0.9887 |
| A | Mean GFP | <**0.0001**↓ | <**0.0001**↓ | <**0.0001**↓ | <**0.0001**↑ | <**0.0001**↓ | 0.9852 | **0.0004**↓ | **0.0144**↓ | **0.0062**↓ | 0.4032 | **0.0025**↓ | 0.4054 |
| A | Coverage | 0.4368 | 0.3236 | 0.4580 | 0.5475 | 0.6622 | 0.6855 | 0.6172 | 0.4580 | 0.9123 | 0.8372 | 0.5498 | 0.6374 |
| B | Mean Occurrence | <**0.0001**↑ | <**0.0001**↑ | <**0.0001**↑ | 0.2795 | **0.0411**↑ | 0.0588 | **0.0011**↑ | **0.0272**↑ | **0.0309**↑ | 0.0782 | 0.2538 | 0.1788 |
| B | Mean Duration | <**0.0001**↓ | <**0.0001**↓ | <**0.0001**↓ | 0.5908 | 0.2538 | 0.4452 | <**0.0001**↓ | <**0.0001**↓ | **0.0020**↓ | 0.8512 | 0.5522 | 0.7802 |
| B | Mean GFP | <**0.0001**↓ | <**0.0001**↓ | <**0.0001**↓ | **0.0001**↑ | **0.0015**↓ | 0.9437 | <**0.0001**↓ | <**0.0001**↓ | **0.0002**↓ | 0.3322 | 0.7762 | 0.6177 |
| B | Coverage | 0.4496 | 0.4580 | 0.2466 | 0.7882 | 0.5211 | 0.8860 | 0.9039 | 0.4054 | 0.2466 | 0.3192 | 0.9157 | 0.4732 |
| C | Mean Occurrence | <**0.0001**↑ | <**0.0001**↑ | <**0.0001**↑ | 0.5615 | 0.2692 | 0.9157 | **0.0002**↑ | **0.0027**↑ | **0.0001**↑ | 0.4732 | 0.8123 | 0.9169 |
| C | Mean Duration | <**0.0001**↓ | <**0.0001**↓ | <**0.0001**↓ | 0.7882 | 0.3869 | 0.5615 | <**0.0001**↓ | **0.0001**↓ | **0.0007**↓ | 0.4580 | 0.8203 | 0.4732 |
| C | Mean GFP | <**0.0001**↓ | <**0.0001**↓ | <**0.0001**↓ | <**0.0001**↑ | <**0.0001**↓ | 0.5343 | **0.0002**↓ | <**0.0001**↓ | <**0.0001**↓ | 0.1019 | 0.1736 | 0.7923 |
| C | Coverage | 0.3245 | 0.5433 | 0.6025 | 0.9288 | 0.9958 | 0.6982 | 0.6338 | 0.9169 | 0.8802 | 0.9077 | 0.9123 | 0.7479 |
| D | Mean Occurrence | <**0.0001**↑ | <**0.0001**↑ | <**0.0001**↑ | 0.4880 | 0.0921 | 0.5522 | <**0.0001**↑ | **0.0002**↑ | <**0.0001**↑ | 0.8577 | 0.9887 | 0.7540 |
| D | Mean Duration | <**0.0001**↓ | <**0.0001**↓ | <**0.0001**↓ | 0.5077 | **0.0083**↓ | 0.1418 | <**0.0001**↓ | <**0.0001**↓ | **0.0002**↓ | 0.3758 | 0.6554 | 0.5558 |
| D | Mean GFP | <**0.0001**↓ | <**0.0001**↓ | <**0.0001**↓ | <**0.0001**↑ | <**0.0001**↓ | 0.2538 | <**0.0001**↓ | <**0.0001**↓ | <**0.0001**↓ | 0.2534 | 0.6177 | 0.8782 |
| D | Coverage | **0.0011**↓ | 0.5433 | 0.2538 | 0.8556 | 0.9815 | 0.5908 | 0.8860 | 0.9036 | 0.8372 | 0.8372 | 0.9428 | 0.8203 |
| Microstate Transitions |  |  |  |  |  |  |  |  |  |  |  |  |  |
|  | A→B | **0.0362**↑ | 0.1193 | 0.1143 | 0.5555 | 0.7897 | 0.2376 | 0.6087 | 0.9887 | 0.5475 | 0.2014 | 0.7671 | 0.1191 |
|  | A→C | 0.5475 | 0.8380 | 0.8123 | 0.7279 | 0.7665 | 0.6406 | 0.8802 | 0.9110 | 0.9887 | 0.8123 | 0.6982 | 0.9157 |
|  | A→D | 0.9546 | 0.7987 | 0.8372 | 0.5343 | 0.5062 | 0.7762 | 0.5908 | 0.2538 | 0.3322 | 0.5850 | 0.4580 | 0.9157 |
|  | B→A | **0.0241**↑ | 0.3595 | 0.1613 | 0.5077 | 0.9496 | 0.5558 | 0.5343 | 0.7882 | 0.3758 | 0.2235 | 0.5804 | 0.4299 |
|  | B→C | 0.7671 | 0.9157 | 0.9887 | 0.5762 | 0.8802 | 0.7645 | 0.5558 | 0.2988 | 0.9157 | 0.5891 | 0.5891 | 0.5716 |
|  | B→D | 0.2235 | 0.9157 | 0.7340 | 0.9157 | 0.6087 | 0.7645 | 0.9437 | 0.8802 | 0.4732 | 0.1642 | 0.6149 | 0.9437 |
|  | C→A | 0.8512 | 0.6732 | 0.3322 | 0.9316 | 0.8484 | 0.9157 | 0.9289 | 0.9119 | 0.7882 | 0.8860 | 0.9219 | 0.9219 |
|  | C→B | 0.9635 | 0.6149 | 0.9164 | 0.2221 | 0.6406 | 0.9157 | 0.8880 | 0.7882 | 0.8556 | 0.7479 | 0.6116 | 0.9157 |
|  | C→D | 0.1811 | 0.6622 | 0.3758 | 0.9887 | 0.5908 | 0.4792 | 0.9437 | 0.7882 | 0.2538 | 0.3081 | 0.7434 | 0.6855 |
|  | D→A | 0.7882 | 0.8380 | 0.9157 | 0.6345 | 0.8363 | 0.9123 | 0.3368 | 0.0949 | 0.4732 | 0.9123 | 0.9119 | 0.5498 |
|  | D→B | 0.6116 | 0.8512 | 0.6855 | 0.6142 | 0.8802 | 0.4580 | 0.5433 | 0.9852 | 0.9546 | 0.9157 | 0.7085 | 0.3245 |
|  | D→C | **0.0036**↓ | 0.2320 | 0.1116 | 0.6987 | 0.9288 | 0.4580 | 0.6191 | 0.7540 | 0.9288 | 0.5522 | 0.7882 | 0.6002 |
| All Groups |  |  |  |  |  |  |  |  |  |  |  |  |  |
|  | Mean Occurrence for All | **0.0012**↑ | **0.0003**↑ | **0.0003**↑ | 0.4732 | 0.1908 | 0.5489 | 0.2538 | 0.3750 | 0.5558 | 0.4580 | **0.0382**↓ | 0.9635 |
|  | Mean Duration for All | **0.0012**↓ | **0.0003**↓ | **0.0011**↓ | 0.4732 | 0.1811 | 0.6172 | 0.2538 | 0.3750 | 0.5558 | 0.5343 | 0.1418 | 0.9428 |

**Table S4:** FDR corrected p-values for psilocybin vs baseline data comparison across conditions: This table shows the final p-values of the comparisons between baseline and psilocybin sessions, each calculated with the two-sided Wilcoxon signed-rank test. With the paired t-test instead, the same number of tests (41) were significant; mean GFP of microstates B and D in the music condition were no longer significant (FDR 0.100 and 0.051), and mean GFP of microstate A in meditation and microstate C in resting state became significant (FDR 0.049 and 0.041). Arrows indicate whether a metric was higher (*↑*) or lower (*↓*) under psilocybin.

| Microstate | Metric | Video | Music | Meditation | Resting state |
|---|---|---|---|---|---|
| A | Mean Occurrence | 0.2692 | **0.0079**↑ | **0.0012**↑ | <**0.0001**↑ |
| A | Mean Duration | 0.1900 | **0.0012**↓ | **0.0006**↓ | <**0.0001**↓ |
| A | Mean GFP | 0.4967 | 0.1005 | 0.0585 | **0.0012**↓ |
| A | Coverage | 1.0000 | 0.8933 | 0.8459 | 0.1925 |
| B | Mean Occurrence | 0.7326 | **0.0031**↑ | <**0.0001**↑ | <**0.0001**↑ |
| B | Mean Duration | **0.0412**↓ | **0.0058**↓ | <**0.0001**↓ | **0.0013**↓ |
| B | Mean GFP | 0.5978 | **0.0410**↓ | **0.0074**↓ | **0.0022**↓ |
| B | Coverage | 0.1900 | 0.9890 | 0.8165 | 0.0585 |
| C | Mean Occurrence | 0.1032 | **0.0003**↑ | <**0.0001**↑ | **0.0004**↑ |
| C | Mean Duration | 0.8015 | **0.0002**↓ | **0.0001**↓ | <**0.0001**↓ |
| C | Mean GFP | 0.8015 | 0.0665 | 0.0985 | 0.0665 |
| C | Coverage | 0.2802 | 0.6846 | 0.9026 | 0.8999 |
| D | Mean Occurrence | **0.0073**↑ | **0.0001**↑ | **0.0008**↑ | <**0.0001**↑ |
| D | Mean Duration | 0.5666 | **0.0001**↓ | **0.0001**↓ | <**0.0001**↓ |
| D | Mean GFP | 0.9485 | **0.0187**↓ | **0.0288**↓ | **0.0002**↓ |
| D | Coverage | 0.0722 | 0.6417 | 0.8015 | 0.8165 |
| **Microstate Transitions** |  |  |  |  |  |
|  | A→B | 0.3820 | 0.5268 | 1.0000 | 0.3500 |
|  | A→C | 0.8015 | 0.7011 | 0.8015 | 0.4967 |
|  | A→D | 0.2815 | 0.6417 | 0.9458 | 0.4967 |
|  | B→A | 0.1619 | 0.7011 | 0.8015 | 0.8015 |
|  | B→C | 0.8176 | 0.7983 | 0.8015 | 0.2590 |
|  | B→D | 0.5978 | 0.8176 | 0.6964 | **0.0245**↑ |
|  | C→A | 0.8015 | 0.7326 | 0.9890 | **0.0271**↓ |
|  | C→B | 0.9192 | 0.9192 | 0.8015 | 0.9468 |
|  | C→D | 0.1607 | 0.7071 | 0.7983 | 0.8176 |
|  | D→A | 0.5268 | 0.6478 | 0.8560 | 0.2839 |
|  | D→B | 0.8165 | 0.4691 | 0.5268 | 0.1360 |
|  | D→C | 0.2802 | 0.9192 | 0.7983 | 0.9468 |
| **All Groups** |  |  |  |  |  |
|  | Mean Occurrence for All | 0.1442 | **0.0012**↑ | **0.0035**↑ | **0.0115**↑ |
|  | Mean Duration for All | 0.1442 | **0.0012**↓ | **0.0020**↓ | **0.0074**↓ |

**Table S5:** FDR corrected p-values comparing the change from baseline to psilocybin between MBCT and non-MBCT groups: For each participant with both sessions in a condition, the psilocybin-minus-baseline difference was computed, and the two groups were compared with the two-sided Mann–Whitney U test, as in Table S2. All tests were FDR corrected together. Dashes mark the two video comparisons that could not be tested, because fewer than three MBCT participants had all four microstates retained in both sessions.

| Microstate | Metric | Video | Music | Meditation | Resting state |
|---|---|---|---|---|---|
| A | Mean Occurrence | 0.8601 | 0.9729 | 0.8601 | 0.9403 |
| A | Mean Duration | 0.9403 | 0.9403 | 0.9971 | 0.9403 |
| A | Mean GFP | 0.9729 | 0.9403 | 0.9403 | 0.9403 |
| A | Coverage | 0.9971 | 0.9403 | 0.9403 | 0.9572 |
| B | Mean Occurrence | 0.9403 | 0.9971 | 0.9403 | 1.0000 |
| B | Mean Duration | 0.9403 | 0.9403 | 0.9403 | 0.9403 |
| B | Mean GFP | 0.9403 | 0.9403 | 0.8601 | 0.9403 |
| B | Coverage | 0.9403 | 0.9208 | 0.8601 | 0.9403 |
| C | Mean Occurrence | 1.0000 | 0.9403 | 0.9403 | 0.9208 |
| C | Mean Duration | 0.9350 | 0.9403 | 0.9403 | 0.9704 |
| C | Mean GFP | 0.9729 | 0.9729 | 0.9403 | 0.9403 |
| C | Coverage | 0.9403 | 0.9403 | 0.9403 | 0.8601 |
| D | Mean Occurrence | 0.9403 | 0.9403 | 0.9403 | 0.9403 |
| D | Mean Duration | 0.9403 | 0.9403 | 0.9761 | 0.9403 |
| D | Mean GFP | 0.9403 | 0.9403 | 0.9403 | 0.9537 |
| D | Coverage | 0.9403 | 0.9403 | 0.9403 | 0.9403 |
| **Microstate Transitions** |  |  |  |  |  |
|  | A→B | 0.9403 | 0.9403 | 0.9971 | 0.9208 |
|  | A→C | 0.8601 | 0.9761 | 0.9971 | 0.8601 |
|  | A→D | 0.9403 | 0.9403 | 0.8601 | 0.9729 |
|  | B→A | 0.9403 | 0.9403 | 0.9403 | 0.9403 |
|  | B→C | 0.9403 | 0.9403 | 0.8601 | 0.9403 |
|  | B→D | 0.9403 | 0.9729 | 0.9971 | 0.8601 |
|  | C→A | 0.9704 | 0.9537 | 0.9729 | 0.8601 |
|  | C→B | 0.9403 | 0.9403 | 0.8601 | 0.9403 |
|  | C→D | 0.9403 | 0.9403 | 0.9729 | 0.9403 |
|  | D→A | 0.9403 | 0.8601 | 0.9403 | 0.9403 |
|  | D→B | 1.0000 | 0.9729 | 0.9403 | 0.9403 |
|  | D→C | 0.9403 | 0.9403 | 0.9403 | 0.9403 |
| **All Groups** |  |  |  |  |  |
|  | Mean Occurrence for All | – | 0.9971 | 0.9971 | 0.9403 |
|  | Mean Duration for All | – | 0.9729 | 0.9761 | 1.0000 |

**Table S6:** Total explained variance compared across conditions, sessions and groups: Condition and session comparisons used the two-sided Wilcoxon signed-rank test on participants with both recordings; the difference is the median paired difference (first minus second), in percentage points (pp), and *n* is the number of pairs. Group comparisons used the two-sided Mann–Whitney U test; the difference is the MBCT median minus the non-MBCT median, and *n* is the number of participants. FDR correction was applied separately within each of the three families of tests. *^∗^p*_FDR_ *<* 0.05.

| Session | Comparison | *n* | Difference (pp) | *p* | *p*<sub>FDR</sub> |
|---|---|---|---|---|---|
| *Condition, within each session (12 tests)* |  |  |  |  |  |
| Baseline | Video vs. resting state | 52 | −10.34 | 9.9 × 10<sup>−10</sup> | 6.0 × 10<sup>−9*</sup> |
| Baseline | Video vs. meditation | 53 | −9.77 | 5.6 × 10<sup>−10</sup> | 6.0 × 10<sup>−9*</sup> |
| Baseline | Video vs. music | 53 | −7.32 | 1.9 × 10<sup>−9</sup> | 7.6 × 10<sup>−9*</sup> |
| Baseline | Resting state vs. meditation | 59 | 0.78 | 0.022 | 0.029<sup>*</sup> |
| Baseline | Resting state vs. music | 59 | 2.25 | 3.1 × 10<sup>−6</sup> | 4.6 × 10<sup>−6*</sup> |
| Baseline | Meditation vs. music | 60 | 1.42 | 2.1 × 10<sup>−6</sup> | 3.5 × 10<sup>−6*</sup> |
| Psilocybin | Video vs. resting state | 39 | −7.68 | 1.8 × 10<sup>−7</sup> | 3.7 × 10<sup>−7*</sup> |
| Psilocybin | Video vs. meditation | 39 | −6.39 | 4.1 × 10<sup>−8</sup> | 9.9 × 10<sup>−8*</sup> |
| Psilocybin | Video vs. music | 39 | −6.36 | 3.6 × 10<sup>−8</sup> | 9.9 × 10<sup>−8*</sup> |
| Psilocybin | Resting state vs. meditation | 52 | −0.18 | 0.949 | 0.963 |
| Psilocybin | Resting state vs. music | 51 | 0.00 | 0.963 | 0.963 |
| Psilocybin | Meditation vs. music | 52 | 0.29 | 0.942 | 0.963 |
| *Session, within each condition (4 tests)* |  |  |  |  |  |
| Both | Psilocybin vs. baseline: video | 34 | 1.28 | 0.256 | 0.341 |
| Both | Psilocybin vs. baseline: resting state | 48 | −2.87 | 5.4 × 10<sup>−4</sup> | 0.002<sup>*</sup> |
| Both | Psilocybin vs. baseline: meditation | 51 | −2.61 | 0.002 | 0.005<sup>*</sup> |
| Both | Psilocybin vs. baseline: music | 49 | 0.05 | 0.752 | 0.752 |
| *Group, within each session and condition (8 tests)* |  |  |  |  |  |
| Baseline | MBCT vs. non-MBCT: video | 53 | −3.44 | 0.242 | 0.484 |
| Baseline | MBCT vs. non-MBCT: resting state | 59 | −0.66 | 0.425 | 0.486 |
| Baseline | MBCT vs. non-MBCT: meditation | 60 | −2.82 | 0.160 | 0.484 |
| Baseline | MBCT vs. non-MBCT: music | 60 | −2.60 | 0.102 | 0.484 |
| Psilocybin | MBCT vs. non-MBCT: video | 39 | 1.95 | 0.388 | 0.486 |
| Psilocybin | MBCT vs. non-MBCT: resting state | 52 | 2.38 | 0.213 | 0.484 |
| Psilocybin | MBCT vs. non-MBCT: meditation | 54 | 1.80 | 0.401 | 0.486 |
| Psilocybin | MBCT vs. non-MBCT: music | 52 | −0.78 | 0.862 | 0.862 |

## Footnotes

1 This value was chosen for faster computation.

